# Associative learning reshapes the balance of striatal cell-type-specific activity during directional sensorimotor transformations

**DOI:** 10.64898/2026.12.02.769202

**Authors:** Gabriela Rodriguez-Morales, Benjamin Graham, Samme Xie, Colin Porter, Yuxin Tong, Mark Howe

## Abstract

Sensory-guided behavior depends on learned associations that link arbitrary cues to appropriately directed actions. It remains unclear whether the striatum is necessary to transform these learned associations into actions in real time, and how learning shapes the encoding of cue–action associations across striatal output pathways. We trained head-fixed mice on a task in which arbitrary visual cues instructed leftward or rightward locomotor turns. Acute optogenetic inhibition of dorsomedial striatum (DMS) during expert performance reduced choice accuracy while largely sparing locomotor execution and reward-anticipatory licking, indicating a selective role in using learned cues to direct movement. We then imaged direct- and indirect-pathway spiny projection neurons (dSPNs and iSPNs) simultaneously, first with familiar cues and then after a new pair of cues was introduced. This design enabled comparison of dSPN and iSPN activity during the same actions, with and without a learned cue-action association. Both cell types increased their activity at movement onset, with more cells preferring contralateral than ipsilateral actions in both the familiar and new cue phases. Despite this similar action encoding across pathways and phases, a pronounced dSPN-favored imbalance accompanied contralateral, but not ipsilateral, movements. This imbalance was present during expert performance but absent during the same actions before the new cue-action associations were learned. These findings suggest a model in which learning adjusts the relative influence of cue-related inputs onto movement-responsive dSPNs and iSPNs, generating DMS pathway imbalances that support accurate cue-guided locomotion.

## Introduction

The striatum plays a central role in learning and expressing associations between sensory representations and action (Balleine and O’Doherty, 2010; Cox and Witten, 2019). Dorsomedial striatum (DMS) is particularly well positioned to support visually guided behavior: it receives convergent input from visual, associative, and motor cortical regions and contains neurons responsive to both sensory cues and upcoming actions (Hintiryan et al., 2016; Hunnicutt et al., 2016; Khibnik et al., 2014; Nonomura et al., 2018; Peters et al., 2021; Reig and Silberberg, 2014; Thorn et al., 2010). Manipulations have implicated dorsal striatal circuits in sensory-guided decisions, evidence accumulation, and learned stimulus-response behavior, but their effects depend strongly on specific task demands (Bolkan et al., 2022; Featherstone and McDonald, 2004; Ragozzino et al., 2002; Wang et al., 2018; Yartsev et al., 2018; Znamenskiy and Zador, 2013). Conversely, other studies have found that dorsal striatal perturbations can leave appropriate choices relatively intact, instead slowing responses or altering movement kinematics, suggesting that striatal involvement in online sensorimotor transformations may depend on the specific task and striatal territory engaged (Bolkan et al., 2022; Dudman and Krakauer, 2016; Fukabori et al., 2012; Mizes et al., 2023; Reinhold et al., 2025). It therefore remains unclear whether DMS activity is required during performance to translate an arbitrary sensory cue into the appropriate learned action, rather than contributing primarily to reward prediction, movement execution, or learning.

Striatal output is carried by direct- and indirect-pathway spiny projection neurons (dSPNs and iSPNs). Classical basal ganglia models propose broadly opposing influences of these pathways on movement (Albin et al., 1989; DeLong, 1990), a framework supported in part by cell-type-specific stimulation and inhibition studies (Bateup et al., 2010; Durieux et al., 2012; Freeze et al., 2013; Kravitz et al., 2010). However, in vivo recordings have consistently shown co-activation of dSPNs and iSPNs during action initiation and ongoing behavior (Cui et al., 2013; Jin et al., 2014; Klaus et al., 2017), arguing against simple opposing dynamics across pathways. Despite this widespread co-activation, dSPNs and iSPNs can exhibit distinct patterns of sensory-, movement-, reward-, and decision-related activity under particular behavioral conditions (Markowitz et al., 2018; Nonomura et al., 2018; Shin et al., 2018; Sippy et al., 2015; Tang et al., 2024). Yet, with notable exceptions, most studies have measured dSPN and iSPN dynamics separately, limiting direct assessment of their relative population activity. Moreover, these pathway differences have generally been characterized after animals have learned the relevant behavior, leaving unresolved whether they emerge through associative learning or instead reflect intrinsic differences in how dSPNs and iSPNs represent sensory information or movement. Using simultaneous dSPN/iSPN Ca^2+^ imaging, we recently found that dSPNs and iSPNs are broadly co-active during goal-directed locomotion but develop dynamic, experience-dependent imbalances across learned trajectories, strongest within ensembles representing task-relevant spatial locations (Tong et al., 2024). Whether comparable imbalances arise when an arbitrary cue specifies which directional action to produce is unknown.

To address this, we trained head-fixed mice to turn left or right according to arbitrary visual cues then introduced new cues to examine how dSPN/iSPN representations depended on acquisition of the learned association. Optogenetic inhibition acutely impaired accurate choice while largely sparing movement execution, demonstrating a role for DMS in expressing learned cue-guided actions. Simultaneous dSPN/iSPN Ca^2+^ imaging showed that learning reorganized existing directional action representations rather than creating new ones. Movement direction was represented in both pathways before new cue-action associations were learned, but expert contralateral actions were accompanied by a pronounced dSPN-favored imbalance within movement-responsive populations.

## Results

### Dorsomedial striatal activity is required for accurate expression of learned visuomotor associations

We trained head-fixed mice to associate arbitrary visual cues with leftward or rightward locomotor responses on a spherical treadmill. On each trial, one of two visual cues were presented, indicating the correct running direction toward a rewarded goal location (Figure 1A). Trials began after mice maintained continuous stillness for 1-2 s, at which point the visual cue was presented and mice were free to initiate the instructed movement. With training, mice learned the cue-direction associations and reached stable performance above 75% correct.

**Figure 1.**
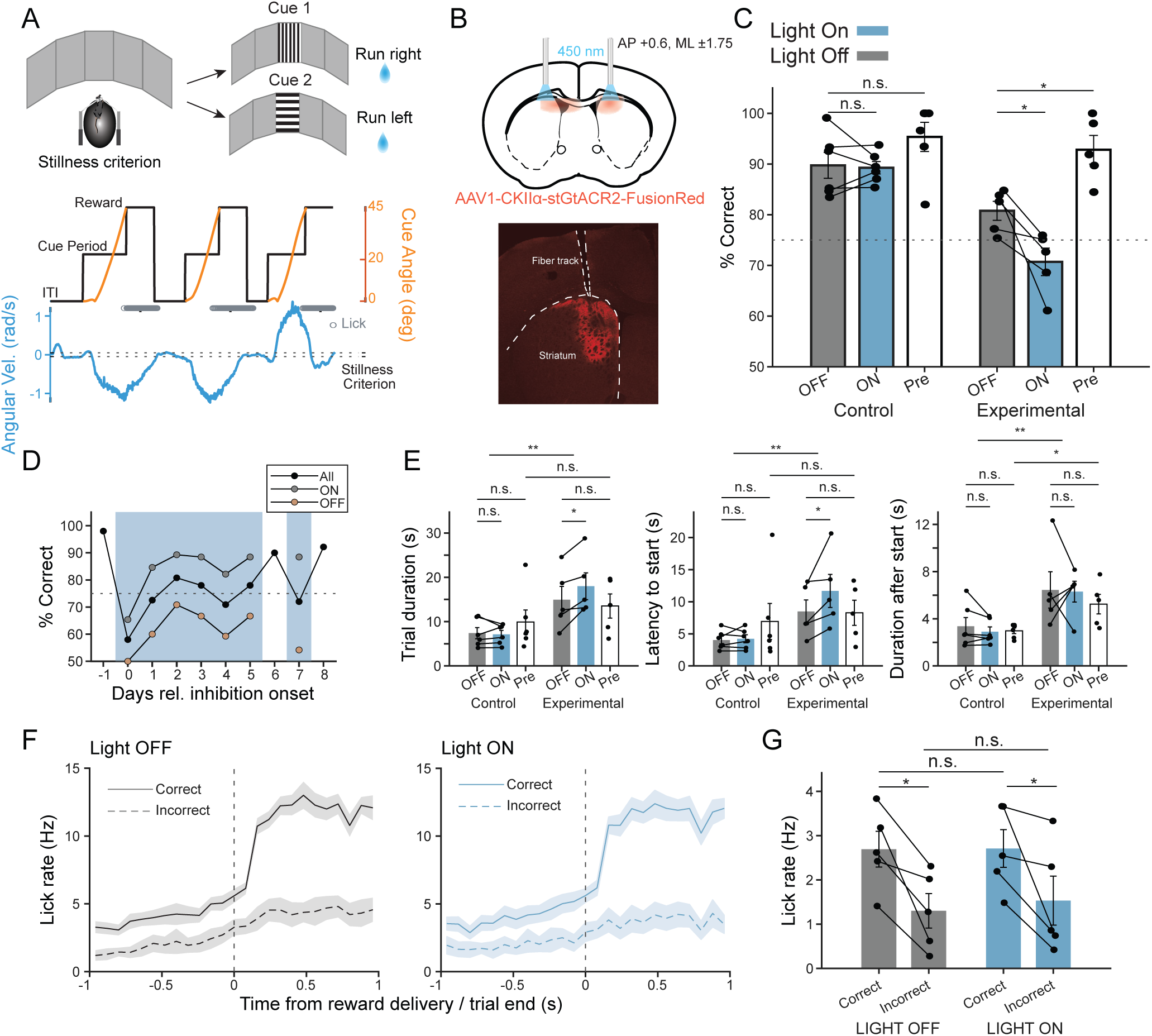
DMS inhibition impairs learned visual cue-guided directional choice. (A) Schematic of the visual cue-guided locomotion task. Following a 1–2 s period of continuous stillness, one of two visual cues instructed a leftward or rightward locomotor response to obtain reward. Bottom, representative behavioral traces showing task phase (black), cue angle (orange), angular velocity (blue), and lick events (gray). Dotted horizontal lines indicate the stillness criterion. (B) Bilateral optogenetic inhibition of dorsomedial striatum (DMS). AAV1-CKIIα-stGtACR2-FusionRed was expressed bilaterally in DMS and illuminated through implanted optical fibers (450 nm; AP +0.6 mm, ML ±1.75 mm). Bottom, representative histological section showing stGtACR2-FusionRed expression and an optical fiber track. During inhibition sessions, light was delivered continuously on a randomly selected 50% of trials, beginning in the intertrial interval after the 4-s outcome period and continuing through trial completion. (C) Choice accuracy in control (n = 6 mice) and stGtACR2-expressing experimental mice (n = 5 mice) during pre-inhibition sessions (Pre) and light-OFF and light-ON trials during inhibition sessions. Dotted horizontal line indicates the 75% performance criterion. Statistical comparisons as indicated; *p < 0.05; n.s., not significant; one-tailed Wilcoxon signed-rank test. (D) Choice accuracy across days relative to the onset of optogenetic inhibition for one representative experimental mouse, shown for all trials and separately for light-OFF and light-ON trials. Blue shading indicates the inhibition-testing period; dotted horizontal line indicates the 75% performance criterion. (E) Total trial duration (left), latency from cue onset to movement initiation (middle), and duration from movement onset to trial completion (right) during Pre, light-OFF, and light-ON conditions in control and experimental mice. Statistical comparisons as indicated; *p < 0.05, **p < 0.01; n.s., not significant. Within-group comparisons, one-tailed Wilcoxon signed-rank test; between-group comparisons, one-tailed Wilcoxon rank-sum test. (F) Lick rates in experimental mice (n = 5) aligned to reward delivery on correct trials and trial end on incorrect trials during light-OFF (left) and light-ON (right) trials. Solid and dashed lines indicate correct and incorrect trials, respectively. Lines and shading show estimated means and 95% confidence intervals from linear mixed-effects models with mouse and session as random effects. Vertical line indicates reward delivery or trial end. (G) Mean lick rate during the 1 s preceding reward delivery on correct trials or trial end on incorrect trials during light-OFF and light-ON trials in experimental mice (n = 5). Statistical comparisons as indicated; *p < 0.05; n.s., not significant; one-tailed Wilcoxon signed-rank test. Bars and error bars in (C), (E), and (G) show mean ± SEM; points indicate individual mice.

We first asked whether dorsomedial striatal (DMS) activity was required to express these learned associations. Acute pan-neuronal inhibition of both SPN types was performed by expressing the inhibitory opsin stGtACR2 bilaterally in DMS (Figure 1B) and delivering blue light on a randomly selected half of trials from the intertrial interval through trial completion. DMS inhibition significantly reduced choice accuracy relative to interleaved uninhibited trials in experimental mice (Figure 1C-D; p < 0.05, one-tailed Wilcoxon signed-rank test), and no effect was observed in control animals lacking opsin expression. Performance on uninhibited trials during inhibition sessions was also reduced relative to performance before inhibition sessions began (Pre; Figure 1C; p < 0.05, one-tailed Wilcoxon signed-rank test). This suggests that, in addition to its acute trial-by-trial effect, repeated DMS inhibition may have produced a smaller persistent impairment in maintaining the learned cue-action association.

The reduction in choice accuracy was accompanied by small changes in movement timing but not a gross impairment in locomotor execution. In experimental mice, inhibition slightly increased movement-initiation latency and total trial duration relative to interleaved uninhibited trials (Figure 1E; both p < 0.05, one-tailed Wilcoxon signed-rank tests), whereas the duration from movement onset to trial completion was unchanged (p > 0.05). No corresponding light-dependent differences were observed in control mice. Experimental mice also showed longer trial durations and movement-initiation latencies than controls across light conditions (Figure 1E; indicated comparisons), suggesting group differences that were independent of acute inhibition and may partly reflect their lower overall task accuracy during inhibition sessions. Notably, DMS inhibition did not alter anticipatory spout licking: lick rates were greater on correct than incorrect trials under both light-off and light-on conditions (Figure 1F–G; both p < 0.05). Together these results indicate that DMS inhibition selectively impacted visually guided choice accuracy independently of the ability to grossly execute locomotor responses and predict upcoming reward.

### DMS SPNs represent upcoming movement direction during both expert performance and prior to learning new cue associations

We next examined cell-type-specific DMS activity during task performance using simultaneous two-photon imaging of direct- and indirect-pathway spiny projection neurons (dSPNs and iSPNs). A pan-neuronal calcium indicator was expressed in DMS (Figures 2A and 2B). In Drd1a-tdTomato mice (n = 7), tdTomato-positive neurons were identified as dSPNs and tdTomato-negative SPNs as putative iSPNs, allowing both populations to be recorded within the same imaging fields. An additional Adora2a-Cre cohort (n = 3), in which iSPNs were positively identified, was used to validate the pathway-specific effects described below.

**Figure 2.**
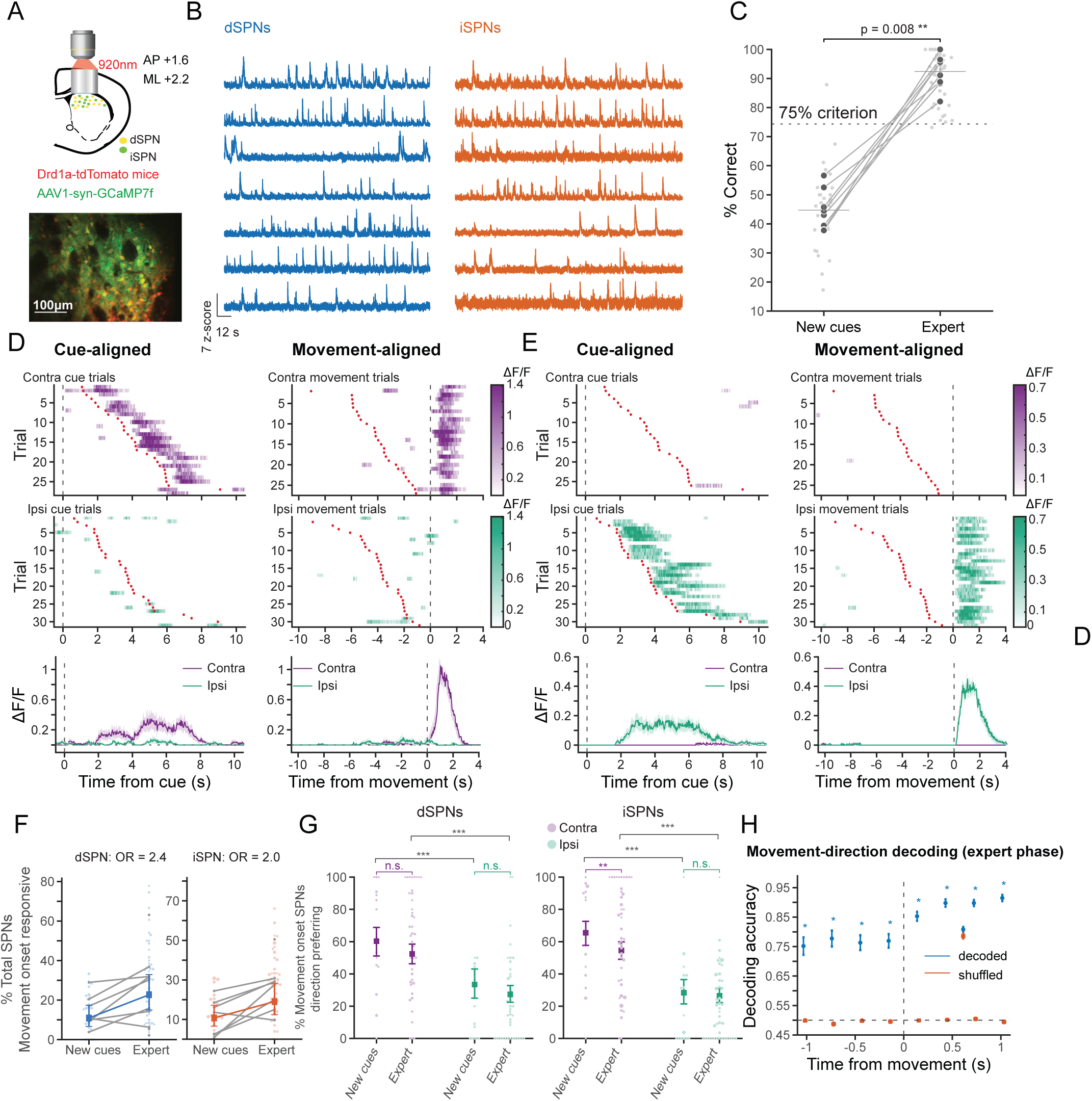
DMS SPNs represent upcoming movement direction during both expert and new-cue performance. (A) Schematic of the two-photon imaging approach used to simultaneously record direct- and indirect-pathway spiny projection neurons (dSPNs and iSPNs) in DMS of Drd1a-tdTomato mice expressing pan-neuronal GCaMP7f. Bottom, representative imaging field showing tdTomato-positive dSPNs and putative iSPNs. Scale bar, 100 µm. (B) Representative simultaneously recorded calcium traces from dSPNs and putative iSPNs. Traces show z-scored ΔF/F. (C) Choice accuracy during expert performance and following introduction of a new pair of visual cues (“New cues”; n = 8 mice). Points indicate individual mice and lines connect measurements from the same mouse; dashed line indicates the 75% performance criterion. p = 0.008, two-sided Wilcoxon signed-rank test. (D) Example contralateral movement-preferring dSPN. Top, trial-by-trial ΔF/F aligned to cue onset (left) or movement onset (right), shown separately for contralateral and ipsilateral trials. Red markers indicate movement onset in cue-aligned plots and cue onset in movement-aligned plots. Bottom, mean ΔF/F for contralateral and ipsilateral trials; lines and shading indicate mean ± SEM across trials. (E) Same as (D) for an ipsilateral movement-preferring dSPN. (F) Fraction of dSPNs (left) and iSPNs (right) classified as movement-only responsive during new-cue and expert performance. Estimated mean percentage: dSPN, New cues = 10.9%, Expert = 22.7%; iSPN, New cues = 10.7%, Expert = 19.1%. Odds ratios (ORs) indicate the effect of behavioral phase within each cell type. Binomial mixed-effects model; Wald F-tests: dSPNs, OR = 2.4, p = 8.49 × 10^−9^; iSPNs, OR = 2.0, p = 2.93 × 10^−6^. (G) Directional preference among movement-responsive dSPNs (left) and iSPNs (right) during new-cue and expert performance, showing the fractions classified as contralateral- or ipsilateral-preferring. Estimated mean percentage: dSPN, New cues contra = 60.3%, New cues ipsi = 33.4%, Expert contra = 52.4%, Expert ipsi = 27.3%; iSPN, New cues contra = 65.5%, New cues ipsi = 28.3%, Expert contra = 54.6%, Expert ipsi = 26.5%. Statistical comparisons as indicated; binomial mixed-effects model including cell type × behavioral phase × movement direction interaction, log2 trial count per direction as covariate, and random intercepts for mouse, session, and FOV.; Wald F-tests. **p < 0.01, ***p < 0.001; n.s., not significant. (H) Movement-direction decoding during expert performance. Elastic-net regularized logistic-regression decoders were trained and tested in successive non-overlapping 300-ms windows around movement onset using simultaneously recorded SPN population activity. Decoding accuracy for true movement-direction labels is shown relative to session-specific shuffled-label controls. Asterisks indicate windows in which true decoding significantly exceeded shuffled decoding; *p < 0.05, linear mixed-effects model of the true-minus-shuffled decoding difference, Satterthwaite t-tests with Benjamini-Hochberg correction across windows. Data are shown as mean ± SEM across sessions. See Figures S2E and S2F for the decoder procedure and decoding during the new-cue phase.

To determine how associative learning shapes DMS activity associated with directional actions, we compared neural activity during expert performance with activity after introduction of a new pair of visual cues, when mice generated the same leftward and rightward movements before the new cue-direction associations were established. Choice accuracy dropped to chance levels in the new-cue phase, confirming that mice had not yet reliably learned the new associations (Figure 2C; p = 0.008, two-sided Wilcoxon signed-rank test). Several locomotor measures differed modestly between phases (Figures S1A-S1C), and we explicitly controlled for these behavioral differences in the pathway-comparison analyses below.

To distinguish cue- and movement-related activity, we fit each neuron’s activity with a linear encoding model that separately captured cue- and movement-aligned responses and accounted for cue identity, movement direction, and continuous behavioral variables (Methods). This identified distinct cue- and movement-responsive populations in both pathways, with movement-responsive neurons comprising the largest responsive population (Figure S1D). A larger fraction of both dSPNs and iSPNs was classified as movement responsive during expert than new-cue performance (Figure 2F). However, the temporal relationship between cue and movement events differed between phases (Figure S1A), potentially affecting their separability in the encoding model, so we interpret this difference descriptively. Movement-responsive dSPNs and iSPNs exhibited clear directional selectivity, with individual neurons preferentially active for either contralateral or ipsilateral movements (Figures 2D, 2E, and S2A–S2D). Although both directional preferences were represented, contralateral-preferring neurons significantly outnumbered ipsilateral-preferring neurons in both pathways during both expert and new-cue performance (Figure 2G; binomial mixed-effects model, corrected p < 0.001 for all comparisons between directions within each stage), an effect that persisted after controlling for differences in directional trial counts (Figures S1E and S1F). The smaller cue-responsive populations also showed a greater contralateral preference during expert performance (Figure S3B). However, cue-to-movement reaction times were substantially shorter for contralateral trials in the expert phase (Figure S1A), increasing the temporal overlap between cue- and movement-related activity and potentially reducing their separability in the encoding model. We therefore interpret this apparent learning-related shift in cue-responsive populations cautiously. At the population level, cross-validated decoders classified contralateral versus ipsilateral movements above control accuracy during both expert and new-cue performance (Figures 2H and S2E–S2F). Significant decoding emerged in the expert phase before detectable movement onset and persisted during movement. Together, these results indicate that lateralized movement representations in both dSPNs and iSPNs are expressed before movement initiation and are present during both expert performance and after introduction of new cues, before associations were learned.

### Expert contralateral actions are accompanied by a dSPN-favored activity imbalance

Having established that dSPNs and iSPNs both represented movement direction during expert and new-cue performance, we next asked whether associative learning changed the relative activity of the two pathways within movement-responsive populations. During expert contralateral trials, both pathways were activated around movement onset, but dSPN activity was significantly greater than iSPN activity, producing a dSPN-favored population imbalance around movement initiation and early execution (Figures 3A and 3C; linear mixed-effects model, t-tests on model coefficients, Holm–Bonferroni corrected). In contrast, no comparable imbalance was observed during contralateral trials in the new-cue phase (Figures 3A and 3D), and the dSPN–iSPN difference was significantly greater during expert than new-cue performance (Figure 3G). This effect was direction specific: pathway activity remained comparatively balanced during ipsilateral movements in both phases (Figures 3B, 3E, and 3F), and the expert dSPN bias was significantly greater for contralateral than ipsilateral movements (Figure 3H). The dSPN-favored imbalance was evident before detectable movement onset and persisted through movement initiation and early execution (Figures 3A and 3G). This learning-dependent movement-period effect was not mirrored in the smaller cue-responsive populations, which showed more heterogeneous dSPN/iSPN differences and no consistent expert–new-cue shift (Figures S3E–S3G).

**Figure 3.**
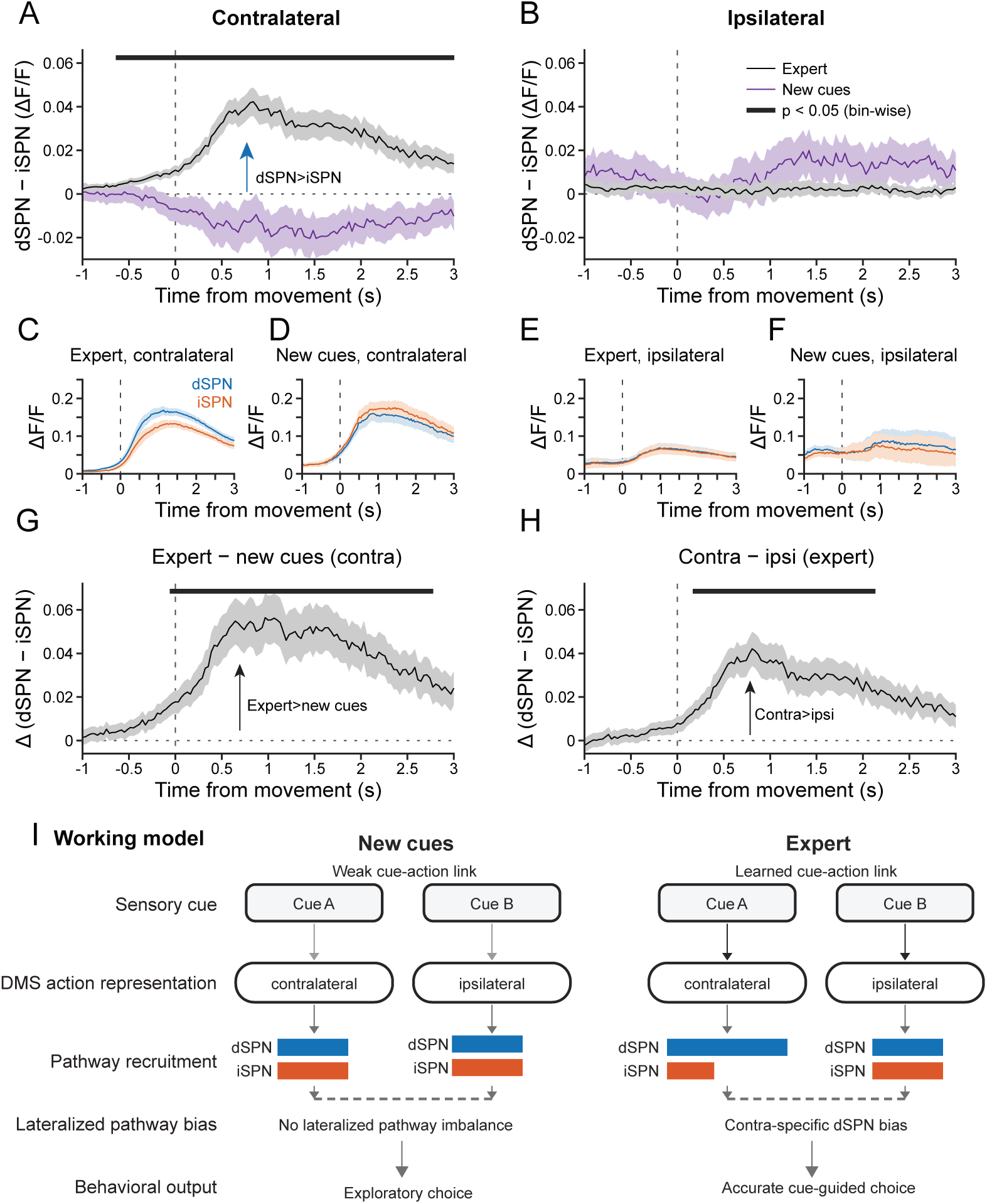
Associative learning establishes a dSPN-favored imbalance in movement-responsive striatal populations during contralateral action. (A) Estimated dSPN–iSPN population activity difference aligned to contralateral movement onset during expert and new-cue performance. Positive values indicate greater dSPN than iSPN activity. Horizontal bar indicates time points with a significant dSPN–iSPN difference during expert performance (p < 0.05, linear mixed-effects model, Holm–Bonferroni corrected across time points). (B) Same as (A) for ipsilateral movements. (C) Mean movement-aligned dSPN and iSPN population activity during expert contralateral trials. (D) Same as (C) for contralateral trials during the new-cue phase. (E) Same as (C) for expert ipsilateral trials. (F) Same as (C) for ipsilateral trials during the new-cue phase. (G) Direct comparison of the dSPN–iSPN difference between expert and new-cue contralateral trials, plotted as expert minus new cues. Positive values indicate a greater dSPN-favored imbalance during expert performance. Horizontal bar indicates time points with a significant interaction between pathway and behavioral phase (p < 0.05, linear mixed-effects model, Holm–Bonferroni corrected across time points). (H) Direct comparison of the dSPN–iSPN difference between contralateral and ipsilateral movements during expert performance, plotted as contralateral minus ipsilateral. Positive values indicate a greater dSPN-favored imbalance during contralateral movements. Horizontal bar indicates time points with a significant interaction between pathway and movement direction (p < 0.05, linear mixed-effects model, Holm–Bonferroni corrected across time points). (I) Working model for learning-dependent pathway imbalance during sensory-guided action. When cue–action associations are new, directional action representations are present in DMS but are not accompanied by a consistent lateralized pathway imbalance. With learning, sensory cues become reliably associated with the appropriate directional action, and contralateral movements are accompanied by a dSPN-favored pathway bias proposed to contribute to accurate cue-guided choice. All population analyses in (A–H) include movement-responsive SPNs. Population activity was quantified from thresholded ΔF/F averaged across cells of each type on individual trials. Lines show linear mixed-effects model estimates and shaded regions indicate 95% confidence intervals. Dashed vertical lines indicate movement onset.

The movement-period imbalance was reproduced when iSPNs were positively identified in Adora2a-Cre mice and when pathway activity was quantified as the fraction of active neurons (Figures S4A and S4B). The effect also persisted after controlling for differences in movement kinematics or cue-to-movement reaction time between expert and new-cue trials (Figures S4C–S4F). To test whether the pathway imbalance reflected differences in the relative timing of dSPN and iSPN activation, as suggested by recent work (Fallon et al., 2026; Lindsey et al., 2025; Zhang et al., 2026), we compared their movement-aligned activity using cross-correlation analysis. dSPN and iSPN activity was closely aligned across conditions, arguing against a systematic timing difference as the source of the imbalance (Figure S4G). Together, these results indicate that learning changes the relative activity of dSPNs and iSPNs within an existing directional movement representation, producing a contralateral-specific dSPN bias during expert performance (Figure 3I).

## Discussion

Our findings support a role for DMS in translating visual information into appropriate directional locomotor actions. Acute DMS inhibition reduced choice accuracy while producing only modest changes in movement timing and largely sparing locomotor execution and reward-anticipatory licking, supporting a specific role in the online sensorimotor transformations required for accurate visually guided behavior. These findings extend prior studies implicating the dorsal striatum in sensory-guided decisions, evidence accumulation, and learned stimulus–response behavior (Bolkan et al., 2022; Ding and Gold, 2012; Pasupathy and Miller, 2005; Yartsev et al., 2018), including work showing that manipulation of sensory corticostriatal projections can bias directional choices according to learned stimulus-response associations (Znamenskiy and Zador, 2013). Although the acute effects of inhibition point to a role in online control, performance was also reduced on uninhibited trials during inhibition sessions relative to pre-inhibition performance (Figure 1C), suggesting an additional contribution of DMS to maintaining or updating learned cue-action associations across trials. This is consistent with evidence that striatal activity is required for trial-to-trial updating of behavioral performance (Reinhold et al., 2025).

The imaging experiments suggest that learning does not simply create a new representation of the appropriate movement. Movement direction was represented in both dSPNs and iSPNs before the new cue associations were established and could be decoded during both expert and new-cue performance. Instead, learning selectively changed the relative activity of the two pathways within movement-responsive populations. We therefore propose that learned sensorimotor transformations may be stored, at least in part, through pathway-specific changes in the weighting of sensory inputs onto action-related striatal populations. Before learning, cue-related inputs may converge onto neurons representing directional actions without strongly biasing relative dSPN/iSPN activity, whereas learning may re-weight these inputs across the two pathways, generating a dSPN-favored imbalance during the same directional movements (Figure 3I). In this framework, associative learning reshapes how cue-related sensory input is translated into pathway-specific output within an action representation, providing a mechanism both for storing the cue–action relationship and for implementing it during behavior.

This model is consistent with the broader observation that direct and indirect pathways are co-active during action, while their relative recruitment can vary with task demands. Although several studies have reported pathway-specific differences during sensory-guided decisions or movement (Markowitz et al., 2018; Nonomura et al., 2018; Sheng et al., 2019; Shin et al., 2018; Sippy et al., 2015; Tang et al., 2024), most have either recorded dSPNs and iSPNs separately or examined their activity after learning, limiting direct assessment of how associative learning changes their relative recruitment. Here, simultaneous imaging revealed a learning-dependent dSPN bias superimposed on strong co-activation of both pathways. Notably, this effect was expressed most clearly in movement-responsive rather than cue-responsive populations, arguing against a simple model in which learning produces a large pathway asymmetry in the sensory response itself. Instead, associative learning may differentially adjust the weights of sensory context-related inputs onto movement-responsive dSPNs and iSPNs, so that learned cues recruit existing movement representations with pathway-specific imbalances. Neuromodulatory signals, including dopamine and acetylcholine, could contribute to establishing these asymmetric weights by regulating corticostriatal plasticity differently across pathways (Augustin et al., 2018; Gerfen and Surmeier, 2011; Shen et al., 2008). Such a mechanism would be compatible with experience-dependent changes in sensory corticostriatal transmission and pathway-specific striatal plasticity described in other learned sensorimotor tasks (Rothwell et al., 2015; Xiong et al., 2015; Yin et al., 2009).

This interpretation extends a principle we recently identified during learned locomotor trajectories. As animals ran toward reward locations in familiar environments, dSPN/iSPN imbalances were not simple reflections of instantaneous movement kinematics, but emerged as representations of progress through the trajectory became reliably coupled to the appropriate locomotor dynamics (Tong et al., 2024). The present findings suggest that the same general principle may apply to a different dimension of motor control. Here, the relevant relationship is between an arbitrary visual cue and the directional movement appropriate to that cue: the directional movement representation was already present before the new cue associations were learned, whereas the contralateral dSPN bias emerged after learning. Thus, pathway imbalance may provide a more general mechanism for coupling task-relevant state representations to the motor dynamics appropriate to those states. In learned trajectories, this relationship can shape acceleration and slowing; during sensory-guided choice, it may also bias movement direction. In this view, opponent influences of the direct and indirect pathways remain a fundamental feature of striatal output, but their expression is configured through learning as particular state representations become reliably associated with particular motor dynamics. Striatal contributions to behavioral control may therefore be strongest in the behavioral contexts (and striatal territories) in which these associations have been established, rather than reflecting a fixed, globally expressed opposition between movement promotion and suppression.

Importantly, the present experiments do not establish that the observed pathway imbalance is itself causally required for accurate choice. Pan-neuronal inhibition demonstrates a requirement for DMS activity, but conventional pathway-specific activation or inhibition would impose much larger shifts in dSPN/iSPN activity than the endogenous imbalance observed here and would therefore provide a poor test of its specific contribution. Establishing causality in future studies will require calibrated manipulations that alter relative pathway recruitment while preserving the overall magnitude and structure of DMS population activity.

## Acknowledgements

This work was supported by a Klingenstein-Simons Foundation fellowship, Whitehall Foundation fellowship, and National Institute of Mental Health (R01 MH125835) to M.W.H., and a National Institute of Mental Health F31 NRSA fellowship (F31 MH126570) to G.R.-M. We thank the Boston University Centers for Neurophotonics and Systems Neuroscience for financial and technical support and the Boston University Animal Science Center for providing central laboratory and animal care and support resources. We thank Raphael Feldman for important pilot experiments that helped clarify the present work.

## Methods

Adult male and female wild-type C57BL/6J (The Jackson Laboratory, strain no. 000664; n = 11), Drd1a-tdTomato mice (The Jackson Laboratory, strain no. 016204; n = 7), and Adora2a-Cre mice (Tg(Adora2a-cre)KG139Gsat/Mmucd; MMRRC:031168-UCD; n = 3) were used for experiments. Mice were 10–17 weeks old and weighed 24–30 g at the time of experiments. Mice were initially group housed and individually housed following surgery under standard laboratory conditions (20–26°C, 30–70% humidity; reverse 12-h/12-h light/dark cycle; lights on at 9 p.m.), with ad libitum access to food and water except during water scheduling. During behavioral training and experiments, mice were water restricted to receive approximately 1 mL of water per day, adjusted as needed to maintain 80–90% of baseline body weight. Experiments were conducted during the dark cycle. All animal care and experimental procedures were approved by the Boston University Institutional Animal Care and Use Committee (protocol no. 201800554) and were performed in accordance with the Guide for the Care and Use of Laboratory Animals.

### Stereotaxic virus injections and optical fiber implants

Mice were anesthetized with isoflurane (3% induction, 1–2% maintenance) and positioned in a stereotaxic frame (Kopf). Intracranial virus injections were performed to express stGtACR2 or GCaMP7f in DMS. For optogenetic inhibition experiments, AAV1-CKIIα-stGtACR2-FusionRed (Addgene; 1.3 × 10^13 GC/mL) was diluted 1:3, 1:5, or 1:10 in PBS across mice. Bilateral injections were made at AP +0.6 mm and ML ±1.75 mm relative to bregma and at DV –2.0, –2.2, and –2.4 mm (Figure 1B). Virus was injected at 300 nL/site at a rate of 100 nL/min using a 33-gauge Hamilton Neuros syringe (#65460-02; Hamilton Company) connected to a Micro Syringe Pump Controller (UMP3 and UMC4; World Precision Instruments). Following injection, bilateral optical fibers (Doric Lenses; 100-µm core diameter) assembled in a custom holder were implanted over DMS and secured to the skull with Metabond (Parkell).

For two-photon imaging experiments, AAV1-hSyn-GCaMP7f (Addgene; 3 × 10^13 GC/mL, diluted 1:4 in PBS) was injected unilaterally into DMS at AP +1.6 mm and ML +2.2 mm relative to bregma and at DV –1.8 and –2.5 mm. Virus was injected at 300 nL/site at 100 nL/min using the same injection system described above. In Adora2a-Cre mice, the Cre-dependent tdTomato reporter pAAV.CAG.LSL.tdTomato (Addgene; 1.1 × 10^13 GC/mL, diluted 1:50 in PBS) was additionally injected at the same AP, ML, and DV coordinates to permit positive identification of iSPNs. Following viral injection, the craniotomy was sealed with Kwik-Sil (World Precision Instruments), and the exposed skull was covered with Metabond to secure a metal headplate before chronic imaging-window implantation.

### Imaging window implants

Nine to fourteen days after viral injection, mice underwent surgery for chronic imaging-window implantation as previously described (Tong et al., 2024). Under anesthesia, the headplate was removed and the existing craniotomy was cleaned and partially enlarged using a circular drill bit (FST #18004-27) mounted on a stereotaxic drill (Foredom K.1070 Micromotor Kit). The surrounding skull was further thinned with a handheld dental drill (Midwest Tradition 790044, Avtec Dental RMWT), and the remaining bone was removed with forceps. Cortical tissue overlying the striatum was carefully aspirated under a surgical microscope (Leica) until fibers of the corpus callosum were visible. These fibers were thinned and partially removed to expose the dorsal striatal surface, without removing striatal tissue. A thin layer of Kwik-Sil (WPI) was applied to the brain surface before insertion of a custom chronic imaging window constructed in-house from a glass coverslip attached to a 2.7-mm-diameter metal cannula. Metabond (Parkell) was applied around the cannula and across the exposed skull to re-secure the headplate. A metal ring centered over the imaging window was then fixed to the skull and headplate using Metabond mixed with carbon powder (Sigma), and the window was covered between imaging sessions to protect it from debris.

### Head fixed behavior apparatus

Mice were head-fixed with their limbs resting on a hollow 8-inch-diameter Styrofoam ball (Smoothfoam) supported by pressurized air in a custom 3D-printed cradle. Ball rotation was measured using two optical mouse sensors (Logitech G203) positioned orthogonally along separate axes. Sensor outputs were processed by a Raspberry Pi 3B+ and converted to analog voltage signals that were acquired through a data acquisition board (NI PCIe-6343; National Instruments). Water rewards were delivered through a drinking spout connected to a 60-mL syringe and controlled by a digitally gated solenoid valve (Neptune Research, #161T012). Licking was detected using a custom capacitive-touch circuit connected to the spout. Solenoid control and acquisition of behavioral and lick signals were handled through the NI-DAQ system. Custom MATLAB software was used to control reward delivery and to visualize and acquire behavioral data.

### Visually cued locomotion task

The task was implemented using the Virtual Reality MATLAB Engine (ViRMEn; Aronov and Tank, 2014), with visual stimuli displayed on an array of computer monitors arranged in a semicircle approximately 35 cm from the mouse at the sides and 40 cm at the front. In each task phase, one of two visual cues were presented on each trial. Cues consisted of black-and-white stripe patterns with matched spatial frequency but different orientations (e.g., horizontal or vertical), with each cue associated with a leftward or rightward locomotor turn to obtain a 7-µL water reward. Cue-direction assignments were counterbalanced across mice. The two cues were presented with approximately equal probability in pseudorandom order, with no more than three consecutive presentations of the same cue.

Angular ball velocity controlled lateral displacement of the visual cue across the monitors in the direction opposite to the mouse’s turn, mimicking visual motion during natural locomotion. Each trial began after the mouse maintained total ball velocity below 0.03 m/s continuously for 1–2 s; movements exceeding this stillness criterion reset the 1–2-s timer. Once the criterion was satisfied, a cue appeared on the central monitor and the mouse was free to turn the ball in either direction. A trial ended when the cue was displaced 45° to the left or right. The cue remained visible for an additional 0.5 s, after which correct trials were followed by delivery of a 7-µL water reward and a 4-s consumption period. Incorrect trials were followed by a 4-s timeout without reward before the next stillness period began.

Before training, water-restricted mice were habituated to the head-fixed behavioral apparatus for up to 3 days. During pre-training, cue displacement was permitted only when the mouse turned in the direction associated with that cue, facilitating acquisition of the task structure and cue-direction associations. Once mice completed approximately one trial per minute under this contingency, they were transferred to the main task, in which the cue could move freely in either direction. Imaging and optogenetic experiments began after mice achieved >75% correct performance for at least three consecutive days. Mice completed a minimum of 30 trials per session. For imaging experiments, following 4–7 days of stable expert performance, a new pair of visual cues was introduced while the required leftward and rightward movements remained unchanged. Imaging during this new-cue phase was performed before the new cue-direction associations were reliably learned, allowing comparison of the same directional movements under expert and newly introduced associative conditions.

### Optogenetic inhibition protocol

For optogenetic inhibition experiments, mice expressing stGtACR2 and control mice lacking opsin expression were trained to stable task performance (>75% correct) as described above. Blue light (450 nm) was delivered bilaterally using a laser diode source (Doric Lenses) coupled through fiber-optic patch cords to the implanted optical fibers (Doric Lenses; 100-µm core diameter). Light power was set to approximately 1.7 mW, measured at the tip of an unimplanted optical fiber. Light delivery was controlled by TTL signals from the NI-DAQ system and was applied continuously on a randomly selected 50% of trials, beginning at the start of the intertrial interval following the 4-s outcome period and continuing through trial completion. Inhibition sessions therefore contained randomly interleaved light-ON and light-OFF trials. Sessions without light delivery were occasionally interspersed between inhibition sessions to assess recovery of task performance and potential persistent effects of repeated DMS inhibition.

### Two-photon imaging

Imaging was performed using a resonant-scanning two-photon microscope (Neurolabware, Scanbox) equipped with either a 20× objective (UMPLFLN, 0.5 NA; Olympus) or a 40× objective (LUMPlanFL N, 0.8 NA; Olympus). Excitation light was supplied by an Insight X3 laser (Spectra Physics). Fields of view measured 750 × 900 µm with the 20× objective and 400 × 575 µm with the 40× objective. GCaMP7f fluorescence was acquired at 920 nm and 31 Hz from one to two imaging fields per mouse per session. A subset of fields was re-identified and imaged longitudinally across days using reference images, anatomical landmarks, and position within the imaging cannula. Each field was recorded for a minimum of 30 trials per session. Laser power was adjusted for each field to permit reliable detection of fluorescence transients while minimizing photobleaching. Each field was also briefly imaged at 1040 nm to visualize tdTomato expression for cell-type identification.

### Analysis

#### Optogenetic experiments

Trial accuracy, trial duration, movement-initiation latency, and duration from movement onset to trial completion were quantified separately for pre-inhibition sessions and for light-OFF and light-ON trials during inhibition sessions. Movement-initiation latency was defined as the interval from cue onset to the first movement exceeding the movement threshold. Anticipatory licking was quantified as the mean lick rate during the 1-s period preceding reward delivery on correct trials or the corresponding trial-end time on incorrect trials. Behavioral and task signals acquired at different sampling rates were resampled to a common time base before analysis.

#### Calcium-imaging behavioral variables

Angular velocity was defined from the yaw component of ball rotation and expressed in m/s. Linear velocity was calculated from the pitch and roll components of ball motion. Angular velocity was smoothed using a 1-s moving average, and angular acceleration was calculated as the temporal derivative of angular velocity and smoothed using a 0.5-s moving average. For imaging analyses, movement onset was defined separately from the task stillness criterion as the first time point at which angular velocity exceeded 0.05 m/s in either direction. Candidate movements were retained only when velocity subsequently remained above threshold for at least 3 s and reached a peak magnitude greater than 0.10 m/s.

Trials were further classified as committed or uncommitted based on the angular-velocity trajectory. Trials were classified as uncommitted if the mouse generated movement exceeding the specified opposite-direction threshold at any time during the cue period, either before or after the identified movement onset. All neural analyses were restricted to committed trials to minimize contamination from trials containing substantial directional switching.

Expert sessions were defined as sessions with choice accuracy ≥75%. New-cue sessions were defined as sessions collected after introduction of a novel pair of visual cues, before the new cue-direction associations were reliably learned, with choice accuracy <70%.

#### Pre-processing and ROI selection for 2-photon imaging data

Imaging videos were motion corrected using a whole-frame cross-correlation algorithm. Putative neuronal regions of interest (ROIs) were extracted using the CaImAn package, which applies constrained non-negative matrix factorization (CNMF) for source extraction (Giovannucci et al., 2019). ROIs were then manually inspected, and non-cellular or neuropil-like ROIs, ROIs with irregular or dendritic morphology, and ROIs with fluorescence characteristics inconsistent with SPNs were excluded. Rare neurons with unusually large somata or high baseline fluorescence relative to neighboring cells were also excluded as potential striatal interneurons. This ROI-selection and cell-type-identification procedure followed the approach used previously for simultaneous dSPN/iSPN imaging (Tong et al., 2024). Because interneurons comprise only a small fraction of striatal neurons and cannot be identified definitively from these imaging data alone, rare interneuron contamination of unlabeled populations cannot be completely excluded.

Cell type was assigned by manually comparing ROI masks from the green GCaMP7f channel with tdTomato fluorescence in the red channel. In Drd1a-tdTomato mice, ROIs clearly overlapping a tdTomato-positive soma were classified as dSPNs, whereas ROIs clearly lacking tdTomato overlap were classified as putative iSPNs. In Adora2a-Cre mice expressing Cre-dependent tdTomato, tdTomato-positive ROIs were classified as iSPNs and tdTomato-negative ROIs as putative dSPNs. ROIs with partial or ambiguous tdTomato overlap were excluded. This conservative classification procedure was designed to minimize false-positive pathway assignments and was validated by reproducing the principal pathway-dependent effects in the independent Adora2a-Cre cohort.

ΔF/F was calculated using the CaImAn procedure, with baseline fluorescence (F) estimated as the eighth percentile within a 500-frame moving window. For single-cell encoding and population-decoding analyses, each neuron’s ΔF/F trace was Z-scored across the recording session. For analyses of mean dSPN and iSPN population activity and pathway differences around task events, ΔF/F traces were thresholded to isolate significant positive calcium transients. Significant activity was defined as fluorescence exceeding 2 standard deviations above the median of a fitted null distribution. The null distribution was estimated by fitting the session fluorescence distribution with an exponentially modified Gaussian model using maximum-likelihood estimation and truncating the distribution to estimate the noise component.

#### Movement-direction decoding

To predict turning direction from SPN population activity around movement onset, we trained elastic-net regularized logistic-regression decoders for each imaging recording (Musall et al., 2023). For each trial, the Z-scored ΔF/F of each simultaneously recorded dSPN and iSPN was averaged within successive non-overlapping 300-ms windows from –1.2 to +1.2 s relative to movement onset, yielding a trials × cells predictor matrix for each window. A trial was included in a given window only if the entire window occurred after cue onset. Within each repeat, trials from the more frequent movement direction were randomly subsampled to match the number of trials in the less frequent direction. Windows containing fewer than 10 trials per direction after balancing were excluded.

Decoder performance was evaluated using stratified 5-fold cross-validation repeated 10 times, with a new random trial subsample in each repeat. For each outer cross-validation fold, the model was trained on 80% of trials using the `lassoglm` function in MATLAB with a binomial response and elastic-net mixing parameter α = 0.25 (0.25 L1 and 0.75 L2 penalty). Models were fit across 100 λ values with a λ ratio of 10^−4^. The regularization parameter λ was selected within the training data using an inner 4-fold cross-validation procedure as the value producing minimum cross-validated deviance. The selected model was then applied to the held-out outer-fold trials. Decoding accuracy was defined as the fraction of correctly classified held-out trials and was averaged across outer folds and repeats.

A shuffled-label control decoder was trained and evaluated using the identical procedure, except that movement-direction labels were randomly permuted within the training data while labels for held-out test trials remained intact. For each time window, decoding above shuffled control was assessed from the within-recording difference between true-label and shuffled-label decoding accuracy using a linear mixed-effects model with nested random intercepts for mouse, session, and field of view. The model coefficient representing the true-minus-shuffled decoding difference was tested against zero using a t-test with Satterthwaite degrees of freedom. P values were corrected across time windows using the Benjamini–Hochberg procedure, with adjusted p < 0.05 considered significant. Only time windows represented by at least three imaging sessions were tested. Decoder performance is shown as mean ± SEM across recordings (Figures 2H and S2E–S2F).

#### Single neuron selectivity

To separate cue- and movement-related contributions to single-neuron calcium activity, we fit a linear encoding model independently to each active SPN with at least five calcium transients within the analyzed event periods of a session. Z-scored ΔF/F was modeled as:

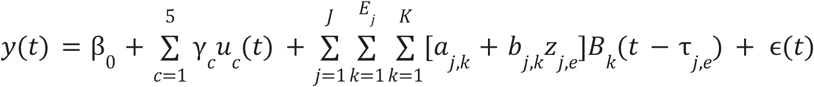

where *u_c_(t)* are five continuous behavioral predictors (lateralized angular velocity and acceleration, linear velocity and acceleration, and visual cue position on the screens), *τ_j_*_,*e*_ is the onset of the *e*-th event of type *j* (cue or movement), *B_k_* are cubic B-splines with five internal knots evenly spaced between –0.5 and +2 s relative to onset (*K*=9 per kernel). Each event block thus comprises a main kernel (*a_j_*_,*k*_) and a direction modulation kernel (*b_j_*_,*k*_), with *z_j_*_,*e*_ = +1 for contralateral and −1 for ipsilateral events. Cue direction was defined by cue identity classified according to their assigned contralateral or ipsilateral action contingencies in both expert and new-cue phases, and movement direction by the contralateral or ipsilateral turn actually executed on that trial. Coefficients were estimated by ordinary least squares with a pseudoinverse, *β = (X^T^X)^+^X^T^y*, and the contralateral and ipsilateral kernels for each event 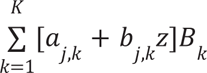.

To quantify the unique variance contributed by each event, we quantified the coefficient of partial determination 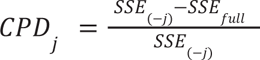, where *SSE_full_* is the sum squared error (SSE) from fitting the full model and *SSE_(—j)_* is the SSE of the reduced model after dropping event *j* (both main and modulation columns). Significance was assessed by Freedman–Lane permutation (Akam et al., 2021), through circularly shifting the reduced-model residual by random lags (>10s, excluding lags that realigned with event windows) to build a null distribution of CPD. The *p* value is calculated using: 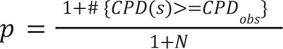 for a random shift *s* and *N* = 2000 permutations. A neuron was classified as cue responsive or movement responsive only when two criteria were met: (1) the corresponding event block explained significant unique variance (Benjamini–Hochberg-adjusted p < 0.05 across neurons within each session and cell type); and (2) at least one reconstructed direction-specific event kernel showed a significant phasic response. For the second criterion, each reconstructed kernel was baseline-subtracted relative to its pre-onset activity, and its lower confidence bound (calculated from the coefficient covariance, with critical values Bonferroni-corrected across neurons and Šidák-corrected across timepoints) was required to remain above zero continuously for at least 300 ms within the first second following event onset. Neurons satisfying the criteria for both cue and movement responsiveness were classified separately (Figure S1D). For analyses of event-specific populations, cue-responsive and movement-responsive populations were restricted to neurons selectively responsive to the corresponding event type, excluding neurons responsive to both cue and movement events.

To test whether the probability of classification as cue responsive or movement responsive differed across behavioral phases (Figures 2F and S3A), we fit binomial mixed-effects models (fitglme, MATLAB; Laplace approximation) containing a cell type × behavioral phase interaction and nested random intercepts for mouse, session, and field of view. Phase effects within each cell type and their interaction were evaluated using contrasts of the fixed-effect coefficients. Phase effects are reported as odds ratios (ORs) with 95% Wald confidence intervals; p values were obtained using Wald F-tests.

Directional preference was assessed separately within cue- and movement-responsive populations. Contralateral and ipsilateral response kernels were reconstructed from the main and direction-modulation terms of the linear encoding model and tested for significant phasic responses as described above. Neurons exhibiting a significant response to contralateral but not ipsilateral events were classified as contralateral-preferring, and vice versa for ipsilateral-preferring neurons. Neurons responsive to both directions were included in the denominator but were not classified as direction-preferring (Figures 2G and S3B). For cue-responsive neurons, direction was defined by cue identity, classified according to its assigned contralateral or ipsilateral action contingency. For movement-responsive neurons, direction was defined by the actual executed turn. Because cue identities were presented at approximately equal frequency, directional trial counts for cue-responsive analyses were approximately balanced, whereas movement-direction counts could become biased, particularly during the new-cue phase. To compare directional preferences across cell types and behavioral phases, we fit a binomial mixed-effects model including a cell type × behavioral phase × direction interaction and log2-transformed directional trial count as a covariate, with the same nested random-effects structure described above. For movement-responsive analyses, sessions with greater than a threefold contralateral-to-ipsilateral trial-count imbalance or fewer than five trials in either direction were excluded. Contralateral-versus-ipsilateral ORs and their changes across behavioral phases were calculated as fixed-effect contrasts at a common trial count. As a control for directional sampling imbalance, the analysis was repeated using only sessions with contralateral and ipsilateral trial counts within 1.4-fold of one another and at least 10 trials in each direction (Figures S1E and S1F).

#### Quantification of dSPN and iSPN population activity

To quantify population-level differences between dSPNs and iSPNs, linear mixed-effects models (fitlme in MATLAB) were fit independently at each time point relative to cue or movement onset. For analyses within a single behavioral condition, the model included cell type as a fixed effect and random intercepts for mouse, session nested within mouse, and field of view nested within session:

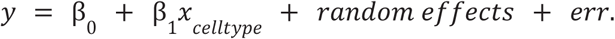

The dependent variable (y) was the mean thresholded ΔF/F across neurons of a given cell type on each trial. Cell type was coded such that the cell-type coefficient represented the dSPN–iSPN activity difference; positive values therefore indicate greater dSPN than iSPN activity.

To compare pathway imbalance across behavioral phases or trial conditions, the model additionally included condition and a cell type × condition interaction:

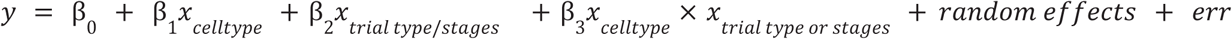

The interaction coefficient quantified the change in the dSPN–iSPN difference between conditions, for example expert minus new-cue performance or contralateral minus ipsilateral trials. The same nested random-effects structure was used. Statistical significance of fixed-effect coefficients was assessed separately at each time point, and p values were Holm–Bonferroni corrected across time points within each comparison. Lines in population plots show model-estimated means or contrasts, and shaded regions indicate 95% confidence intervals of the corresponding model coefficients.

As an alternative measure of population recruitment (Figure S4B), we quantified the fraction of neurons active at each time point. A neuron was classified as active when its unthresholded ΔF/F exceeded 2 standard deviations above that neuron’s mean fluorescence across the session. For each trial and time point, the fraction of active dSPNs and iSPNs was calculated separately and analyzed using the same linear mixed-effects modeling framework.

To control for differences in movement kinematics between expert and new-cue phases (Figures S4C and S4D), analyses were repeated after restricting both phases to trials in which peak angular acceleration in the direction of the turn, measured within 2 s of movement onset, exceeded the median peak acceleration of expert trials. This selection yielded expert and new-cue trial subsets with closely matched angular velocity and acceleration profiles. To control for differences in cue-to-movement reaction time (Figures S4E and S4F), trials from both phases were first restricted to their overlapping log-transformed reaction-time range. The shared range was divided into four quantile bins, and equal numbers of expert and new-cue trials were randomly subsampled within each bin before repeating the pathway-imbalance analysis.

## Declaration of generative AI and AI-assisted technologies in the manuscript preparation process

During the preparation of this work, the authors used ChatGPT (OpenAI) and Claude (Anthropic) to assist with manuscript organization and refinement of scientific writing, as well as code development for statistical analyses. The authors reviewed and edited the output as needed and take full responsibility for the content of the published article.

---

**Figure S1.**
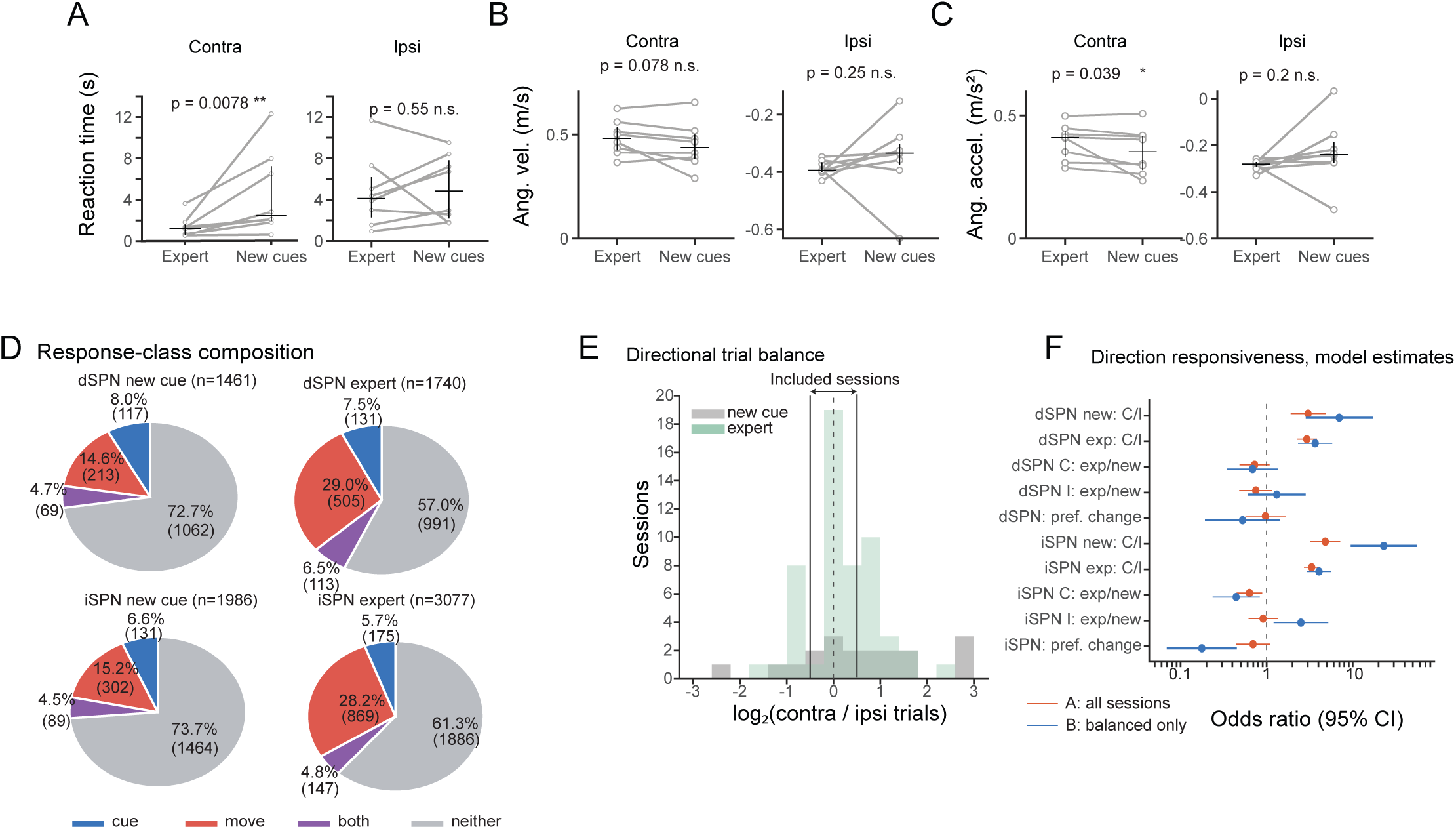
Behavioral differences, response-class composition, and directional trial balance across expert and new-cue phases. (A) Cue-to-movement reaction time for contralateral (left) and ipsilateral (right) trials during expert and new-cue performance. Points indicate individual mice and lines connect measurements from the same mouse. Statistical comparisons as indicated; contralateral, p = 0.0078; ipsilateral, p = 0.55; two-sided Wilcoxon signed-rank tests. (B) Mean angular velocity for contralateral (left) and ipsilateral (right) movements during expert and new-cue performance. Points and lines as in (A). Statistical comparisons as indicated; contralateral, p = 0.078; ipsilateral, p = 0.25; two-sided Wilcoxon signed-rank tests. (C) Mean angular acceleration for contralateral (left) and ipsilateral (right) movements during expert and new-cue performance. Points and lines as in (A). Statistical comparisons as indicated; contralateral, p = 0.039; ipsilateral, p = 0.20; two-sided Wilcoxon signed-rank tests. (D) Composition of encoding-model-defined response classes among recorded dSPNs and iSPNs during new-cue and expert performance. Cells were classified as cue responsive only, movement responsive only, responsive to both cue and movement, or neither. Percentages and cell counts are shown for each category; total numbers of cells analyzed are indicated above each plot. (E) Distribution of contralateral-to-ipsilateral trial balance across imaging sessions during new-cue and expert performance. Trial balance is expressed as log_2_(contralateral/ipsilateral trial count), such that 0 indicates equal numbers of contralateral and ipsilateral trials. Dashed vertical lines indicate the balanced-session criterion used for the restricted analysis in (F) (contra and ipsi trial counts within 1.4-fold, corresponding approximately to –0.5 < log_2_[contra/ipsi] < 0.5; ≥10 trials per direction). (F) Model-estimated directional preferences among movement-responsive dSPNs and iSPNs. Points show odds ratios with 95% confidence intervals for contralateral versus ipsilateral preference within each behavioral phase, expert-versus-new-cue differences within each direction, and the change in directional preference across phases. Estimates are shown for the primary included-session analysis and for the analysis restricted to sessions with balanced contralateral and ipsilateral trial counts as defined in (E). The vertical line at an odds ratio of 1 indicates no difference. Binomial mixed-effects model including cell type × behavioral phase × movement direction interaction and directional trial count as a covariate; see Methods.

**Figure S2.**
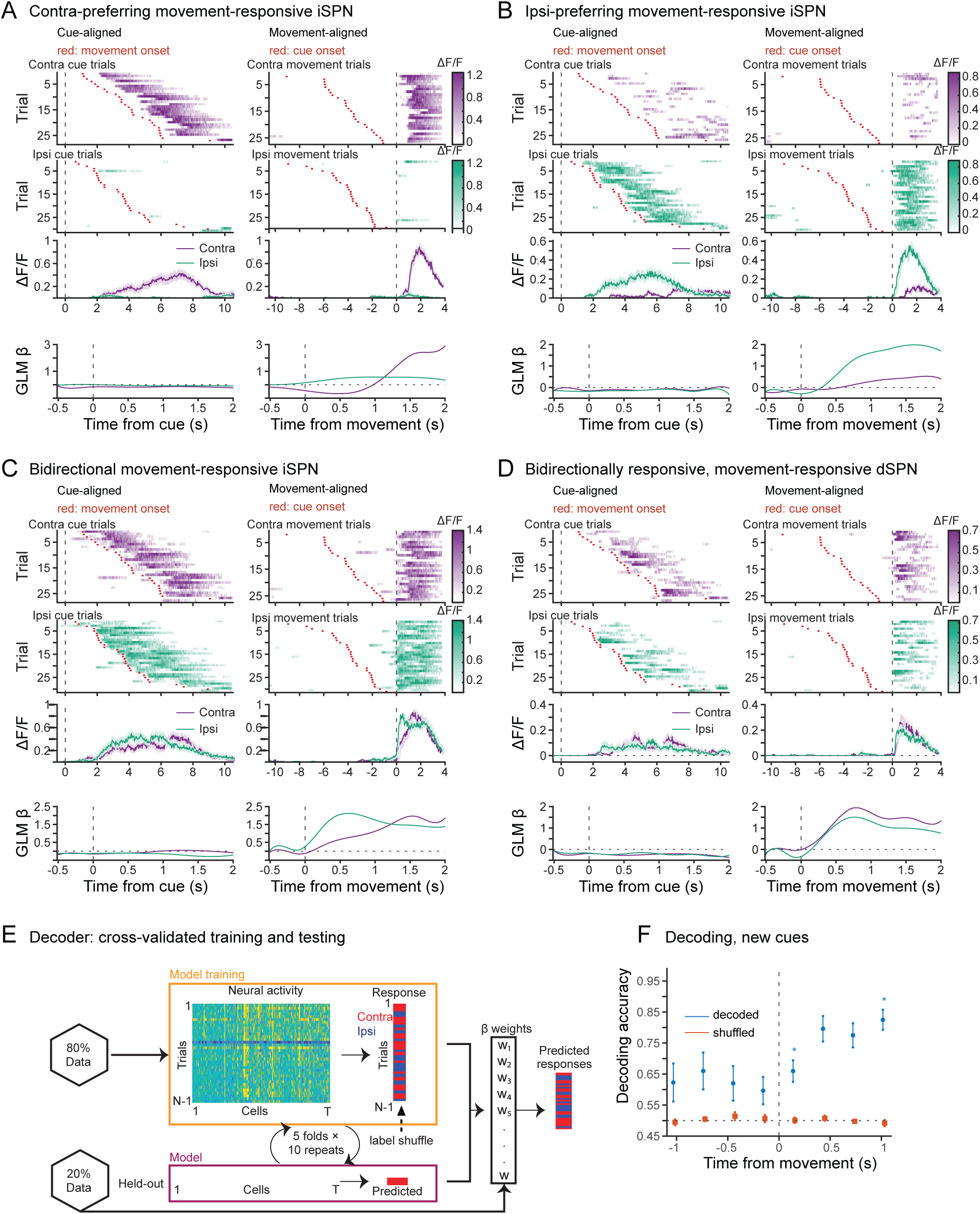
Examples of movement-responsive SPN directional selectivity and movement-direction decoding. (A) Representative contralateral-preferring movement-responsive iSPN. Top, trial-by-trial ΔF/F aligned to cue onset (left) or movement onset (right), shown separately for contralateral and ipsilateral trials. Red markers indicate movement onset in cue-aligned plots and cue onset in movement-aligned plots. Middle, mean ΔF/F for contralateral and ipsilateral trials; lines and shading indicate mean ± SEM across trials. Bottom, reconstructed contralateral and ipsilateral cue- and movement-related kernels from the linear encoding model. (B) Same as (A) for an ipsilateral-preferring movement-responsive iSPN. (C) Same as (A) for a bidirectionally responsive movement-responsive iSPN. (D) Same as (A) for a movement-responsive dSPN with bi-directional responses. (E) Schematic of the movement-direction decoder. For each imaging session and 300-ms time window, simultaneously recorded SPN population activity was used to train an elastic-net regularized logistic-regression model to classify contralateral versus ipsilateral movements. Decoding performance was evaluated using stratified 5-fold cross-validation, with each fold using 80% of trials for training and 20% as held-out test data, repeated 10 times. Within each repeat, trials from the more frequent movement direction were randomly subsampled to balance the two classes. Training labels were shuffled using the same procedure to generate a session-specific control decoder. (F) Movement-direction decoding during the new-cue phase. Decoding accuracy for true movement-direction labels is shown relative to session-specific shuffled-label controls in successive non-overlapping 300-ms windows around movement onset. Points and error bars show mean ± SEM across sessions. Asterisks indicate windows in which true decoding significantly exceeded shuffled decoding; *p < 0.05, linear mixed-effects model of the true-minus-shuffled decoding difference, Satterthwaite t-tests with Benjamini-Hochberg correction across windows.

**Figure S3.**
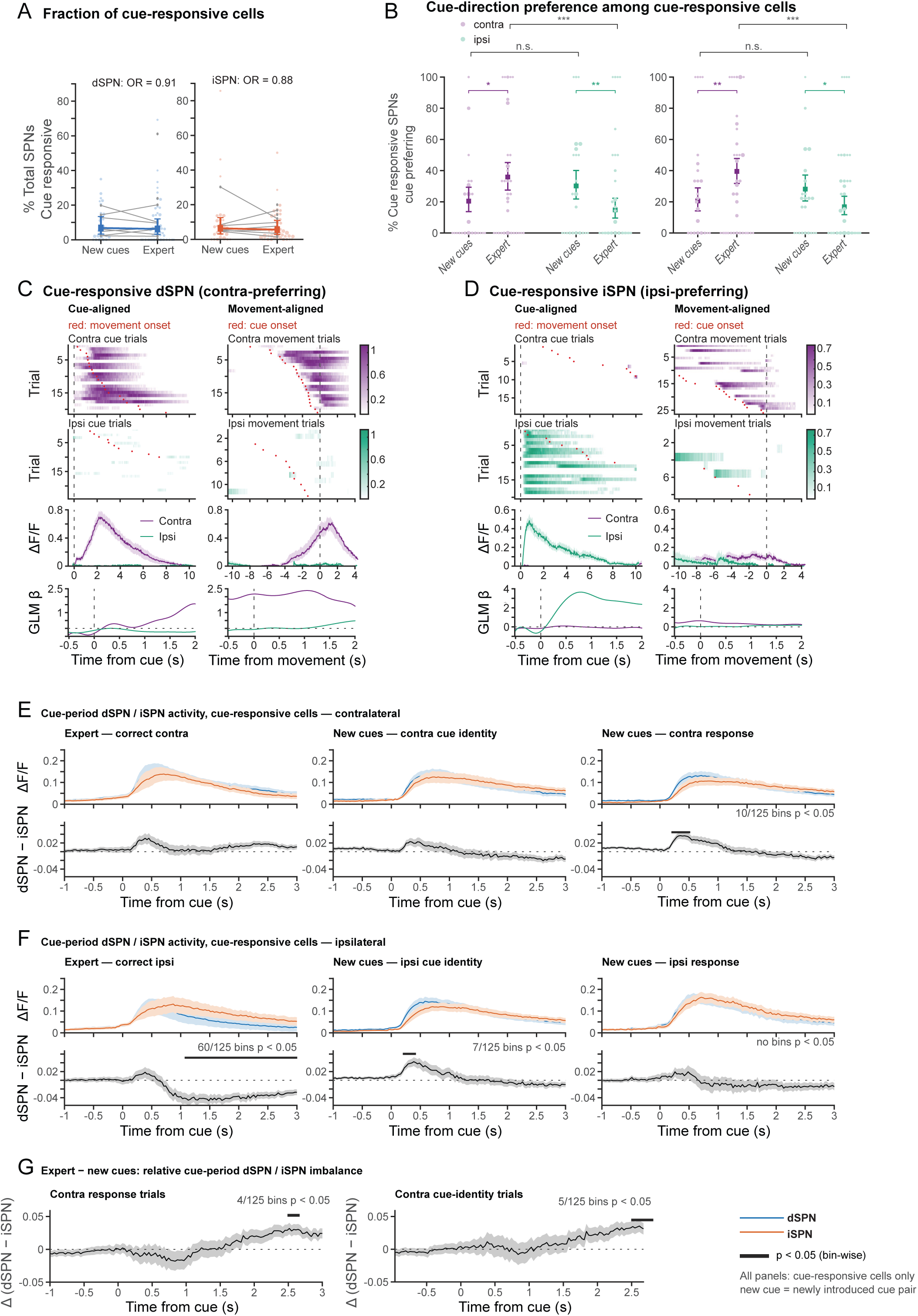
Cue-responsive SPNs do not show the sustained learning-dependent pathway imbalance observed in movement-responsive populations. (A) Fraction of dSPNs (left) and iSPNs (right) classified as cue-only responsive during new-cue and expert performance. Estimated mean percentage: dSPN, New cues = 6.8%, Expert = 6.3%; iSPN, New cues = 6.4%, Expert = 5.2%. Odds ratios (ORs) indicate the effect of behavioral phase within each cell type. Binomial mixed-effects model; Wald F-tests: dSPNs, OR = 0.91, p = 0.66; iSPNs, OR = 0.88, p = 0.50. (B) Directional preference among cue-only responsive dSPNs (left) and iSPNs (right) during new-cue and expert performance, showing the fractions preferentially responsive to cue identities associated with contralateral or ipsilateral movements. Estimated mean percentage: dSPN, New cues contra = 20.4%, New cues ipsi = 30.2%, Expert contra = 35.9%, Expert ipsi = 14.8%; iSPN, New cues contra = 20.6%, New cues ipsi = 28.1%, Expert contra = 39.5%, Expert ipsi = 16.8%. Statistical comparisons as indicated; *p < 0.05, **p < 0.01, ***p < 0.001; n.s., not significant. Binomial mixed-effects model including cell type × behavioral phase × direction interaction and directional trial count as a covariate; Wald F-tests. (C) Representative contralateral-preferring cue-responsive dSPN. Top, trial-by-trial ΔF/F aligned to cue onset (left) or movement onset (right), shown separately for contralateral and ipsilateral trials. Red markers indicate movement onset in cue-aligned plots and cue onset in movement-aligned plots. Middle, mean ΔF/F for contralateral and ipsilateral trials; lines and shading indicate mean ± SEM across trials. Bottom, reconstructed contralateral and ipsilateral cue- and movement-related kernels from the linear encoding model. (D) Same as (C) for an ipsilateral-preferring cue-responsive iSPN. (E) Cue-aligned population activity of cue-responsive dSPNs and iSPNs on contralateral trials. Left, expert correct contralateral trials; middle, new-cue trials grouped by contralateral cue identity; right, new-cue trials grouped by subsequent contralateral response. Top, estimated dSPN and iSPN population activity; bottom, estimated dSPN–iSPN difference. Horizontal bars indicate time points with a significant pathway difference (p < 0.05, linear mixed-effects model, Holm–Bonferroni corrected across time points). (F) Same as (E) for ipsilateral trials, shown for expert correct ipsilateral trials, new-cue trials grouped by ipsilateral cue identity, and new-cue trials grouped by subsequent ipsilateral response. (G) Direct comparison of the cue-aligned dSPN–iSPN difference between expert and new-cue contralateral trials. New-cue trials were grouped by subsequent contralateral response (left) or contralateral cue identity (right). Positive values indicate a greater dSPN-favored imbalance during expert performance. Horizontal bars indicate time points with a significant interaction between pathway and behavioral phase (p < 0.05, linear mixed-effects model, Holm–Bonferroni corrected across time points). Population analyses in (E–G) include cue-responsive SPNs. Lines show linear mixed-effects model estimates and shaded regions indicate 95% confidence intervals.

**Figure S4.**
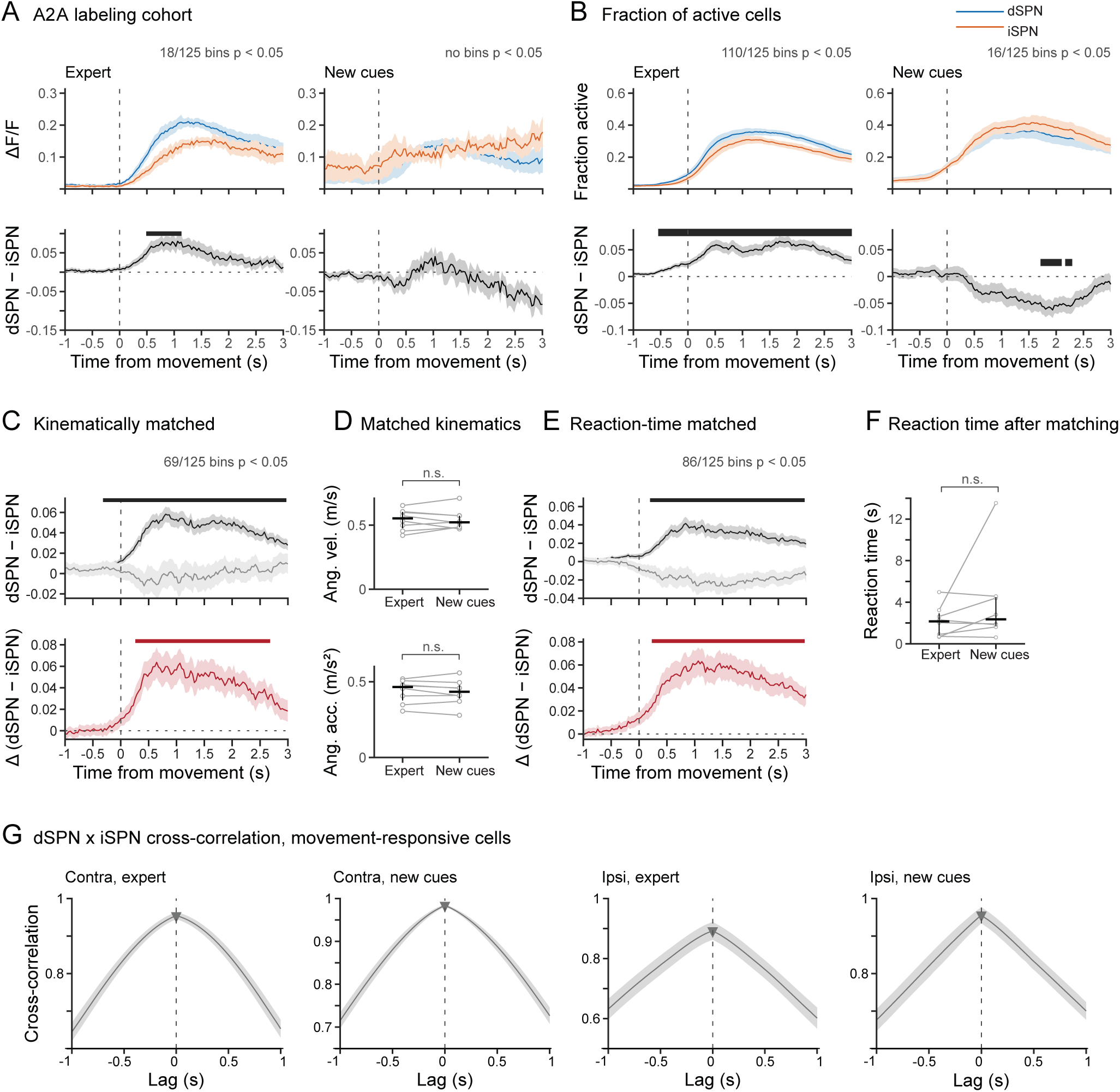
The learning-dependent pathway imbalance is robust to cell-identification, activity-metric, behavioral, and timing controls. (A) Movement-aligned population activity of movement-responsive dSPNs and iSPNs during contralateral movements in an independent Adora2a-Cre cohort, in which iSPNs were positively identified (n = 3 mice). Top, estimated dSPN and iSPN population activity during expert (left) and new-cue (right) performance. Bottom, estimated dSPN–iSPN difference. Horizontal bars indicate time points with a significant pathway difference (p < 0.05, linear mixed-effects model, Holm–Bonferroni corrected across time points). (B) Fraction of movement-responsive dSPNs and iSPNs active across time during contralateral movements in expert (left) and new-cue (right) performance. Bottom, estimated dSPN–iSPN difference in the fraction of active cells. Horizontal bars indicate time points with a significant pathway difference (p < 0.05, linear mixed-effects model, Holm–Bonferroni corrected across time points). (C) Pathway imbalance after matching expert and new-cue contralateral trials for movement kinematics. Top, estimated dSPN–iSPN difference during expert and new-cue performance. Bottom, direct expert-minus-new-cue difference in pathway imbalance. Horizontal bars indicate significant within-phase pathway differences (top) or expert-versus-new-cue differences (bottom; p < 0.05, linear mixed-effects models, Holm–Bonferroni corrected across time points). (D) Angular velocity (top) and angular acceleration (bottom) for the kinematically matched expert and new-cue trials analyzed in (C). Points connected by lines indicate individual mice. Angular velocity, p = 0.95; angular acceleration, p = 0.547; two-sided Wilcoxon signed-rank tests. (E) Pathway imbalance after matching expert and new-cue contralateral trials for cue-to-movement reaction time, plotted as in (C). Horizontal bars indicate significant within-phase pathway differences (top) or expert-versus-new-cue differences (bottom; p < 0.05, linear mixed-effects models, Holm–Bonferroni corrected across time points). (F) Cue-to-movement reaction time after trial matching in (E). Points connected by lines indicate individual mice. p = 0.31, two-sided Wilcoxon signed-rank test. (G) Cross-correlation between movement-aligned dSPN and iSPN population activity for contralateral and ipsilateral movements during expert and new-cue performance. Cross-correlations were computed separately for each imaging session from trial-averaged dSPN and iSPN population activity. Curves and shading show mean ± SEM across sessions. Dashed vertical lines indicate zero lag; markers indicate the lag of maximum cross-correlation. For linear mixed-effects model estimates in (A–C) and (E), shaded regions indicate 95% confidence intervals. All neural analyses include movement-responsive SPNs.

